# Agentic control of cryo-FIB-SEM for autonomous lamella preparation

**DOI:** 10.64898/2026.12.22.776183

**Authors:** Patrick Cleeve, Charles L. Tschirhart, Garrett Greenan, Nikki Jean, Mallak Ali, Mykhailo Kopylov, Sophia Betzler, Sven Klumpe, Bridget Carragher, David A. Agard, Davis Perez

## Abstract

Cryo-electron tomography resolves molecular structure and organization in situ, but preparing lamellae by cryogenic focused ion beam milling remains a bottleneck: assessing grids, choosing sites, placing milling patterns and deciding when to stop polishing depend on an expert operator’s judgement, and scripted automation often fails when a sample departs from what the recipe assumes. We have developed a framework that allows a general-purpose large language model agent (Claude) to autonomously operate a cryo-FIB-SEM to prepare lamellae starting from a plain-language description of the experiment. Built on the open-source fibsemOS and AutoLamella software, the framework combines existing microscope automation with the agent’s ability to interpret images, reason about experimental outcomes and write and execute code. Layered safety controls enforce instrument limits and operator-defined permissions independently of the agent’s reasoning. In four runs across seven grids on two instruments, the agent selected 70 sites and produced 50 intact lamellae, 32 of which it estimated to be 200 nm or thinner. The agent adapted polishing to individual specimens, assessing the outcome of each pass and performing between one and eleven passes per lamella. Offline evaluations of 61 experimental decisions revealed differences between models and showed that domain-specific guidance in the harness improved the agent’s ability to determine when to stop polishing. The agent’s ability to write and execute code also enabled it to extend its own experimental capabilities by developing new tools for image analysis and acquisition that were incorporated into its toolset for subsequent runs. Together, these results establish a framework for delegating extended, adaptive experiments to AI agents. We envisage a new mode of scientific instrumentation in which researchers specify experimental objectives in natural language and agents independently determine how to achieve them, continually improving their strategies through experimentation.

## Introduction

Cryo-electron tomography (cryo-ET) can resolve molecular machines in their cellular environment (Baumeister, 2022; Villa et al., 2013; Young and Villa, 2023). For example, Xue et al. distinguished ribosomes at successive stages of translation inside bacterial cells (Xue et al., 2022). Cellular context matters because membrane lipids can alter a protein’s topology (Bogdanov et al., 2002) and molecular motors such as dynein change conformation as they generate force (Lin et al., 2014). Similarly, Oliver et al. used in situ cryo-ET to resolve herpesvirus capsid assembly and maturation intermediates directly inside the host cell nucleus (Oliver et al., 2026).

Most regions of vitrified eukaryotic cells are too thick to image directly by cryo-ET. Cryogenic focused ion beam (cryo-FIB) milling prepares thin lamellae (Rigort et al., 2012) from the thick cell. For many labs, preparing lamella is an artisanal process that has many points of failure and requires a highly skilled operator, which can limit the number of tomograms acquired (Baumeister, 2022; Wagner et al., 2020).

The structural biology community has invested significant effort in improving the size and quality of the lamella supply for cryo-ET experiments (Lisicki et al., 2026; Tacke et al., 2021; Wolff et al., 2019). In established workflows, site selection and target placement are done manually by an expert operating the focused ion beam scanning electron microscope (FIB-SEM) (Klumpe et al., 2021; Wagner et al., 2020). FIB milling patterns are sometimes placed by hand, and they can also be aligned with the selected target using a variety of software packages (Klumpe et al., 2021; Kuba et al., 2021; Spurný et al., 2023). In SerialFIB, an operator specifies the position and width of each lamella before automated milling. Klumpe et al. subsequently demonstrated automated site selection on a grid of vitrified *Chlamydomonas reinhardtii* cells (Klumpe et al., 2023). At the other end of the workflow, Adaptive Polishing uses signs of impending lamella failure in SEM images to decide when to stop thinning (Glen et al., 2026).

Even a well-established milling sequence can fail when encountering a specimen that changes during the process. Zachs et al. observed lamella bending after a 10 h delay between rough milling and polishing (Zachs et al., 2020). An operator returning to such a site must decide whether the planned cuts are still appropriate, as a misplaced cut can destroy the target. This creates a trade-off between the time required for manual or supervised milling and the risk of lamella loss with scripted automation.

General-purpose AI models can solve multistep problems (Zheng et al., 2026), write code (Cui et al., 2026) and use software tools to control laboratory instruments (Anthropic, 2026). Multimodal models can also interpret images, allowing them to use observations to guide their next action. Recent demonstrations of agentic microscopy include the acquisition and analysis of images from electron and optical microscopes (Wall et al., 2026; Huang et al., 2026), the automation of atomic force microscopy experiments (Mandal et al., 2025) and the iterative conditioning of scanning tunnelling microscope tips using experimental feedback (Cheng et al., 2026). In one recent demonstration, an agent identified candidate failure sites on a semiconductor device and executed a FIB cross-sectioning procedure following explicit human selection of the target and authorization of the milling operation (Spurgeon et al., 2026).

Here we investigate whether a general-purpose agent can be entrusted with both the target selection and FIB-milling of cryo-preserved biological samples over extended periods of unattended microscope operation. This is a compelling challenge on which to develop start-to-finish agentic workflows, as the protocol contains well-defined decision points, but these often depend on complex inputs and can require an enormous variety of responses and outputs. Further, many steps are irreversible.

The product of the fabrication procedure is a physical object that can easily be evaluated by a human researcher. Extensive pre-existing automation efforts provide a robust platform on which to start. We built on fibsemOS (Buckley et al., 2020; Cleeve et al., 2023), developed by several of the authors, to provide a common interface that makes the workflow accessible to AI agents and allows the same tools to run on different instruments.

We used this interface to give the agent access to imaging, stage movement and milling, here demonstrated on two cryo FIB-SEMs. We sought to enable a mode of microscope operation in which an investigator specifies an experimental objective in natural language and delegates its execution to an autonomous agent.

The first question every agentic automation effort needs to answer is about trust. Even when confined to purely digital environments, AI agents have demonstrated the capacity to cause substantial unintended harm (Hugging Face, 2026; Shapira et al., 2026). Agents controlling scientific instruments have also been observed to exceed the scope of their instructions. In experiments with an atomic force microscope, an agent instructed to change the cantilever independently performed additional, potentially hazardous movements of the probe (Mandal et al., 2025). Core to the work described here are the methods we have used to isolate agents from dangerous capabilities while still preserving their ability to execute their tasks. These methods include authentication, permission levels, a restricted tool set, operator overrides and a complete event log.

Across four runs on two cryo-FIB-SEMs, the agent selected 70 sites and produced 50 intact lamellae. It estimated that 32 of these were at most 200 nm thick. In one 10-hour run, the only operator input after the initial instructions was a request at a 2 hour timepoint to limit the run to one grid. These results suggest that laboratories could delegate extended milling sessions while reserving expert attention for unusual specimens and protocol development. Our longer-term goals are to make better use of available FIB-SEM time for cryo-ET experiments and refocus our technical professionals on more experimental research work. Agentic control also provides the opportunity for continuous improvement, where the outcomes of successive experiments are used to develop increasingly efficient strategies for lamella fabrication. These developments represent an important step towards the construction of an autonomous multi-scale biological observatory.

## Results

We gave the agent (Claude Opus 5.5) control of the microscope through fibsemOS by building a Model Context Protocol (MCP) server (MCP is an open standard through which AI agents call external tools) and connecting it to Claude Code. This gave Claude access to the microscope hardware and the fibsemOS workflows alongside its existing coding-agent capabilities.

In early interactive sessions, with an operator giving instructions at the microscope, Claude could reliably carry out basic microscope actions from natural-language instructions, such as acquiring an image, moving the stage or focusing. It could also combine these actions into higher-level tasks that coordinate several subsystems, such as the stage and the FIB and SEM beams, for example acquiring an overview of a grid or running multi-step milling. Tasks that required judgement and an understanding of the sample were harder, and here Claude used its coding abilities to cover multimodal weaknesses and gaps in understanding. When asked to identify the cells and grid bars on a grid, for example, it wrote its own scripts to process the images and extract both. These sessions gave us confidence that Claude could understand an operator’s instructions and carry out individual tasks on the microscope.

We then applied Claude to lamella preparation, where many cells on a grid are milled over sessions of 12 to 24 hours. Much of this workflow is already automated, but key steps still depend on an operator’s experience and judgement, such as selecting sites, judging when milling is complete and configuring the protocol. Performing these steps requires the agent to work autonomously over long sessions, rather than carry out individual tasks under an operator’s direction, and this mode of operation exposed several limitations.

First, images, logs and repeated checks accumulated in the agent’s context over a run, degrading its performance as the context window filled. Second, Claude fixated on single instructions among many, for example re-checking coincidence and focus far more often than needed. Third, it rewrote the same analysis and visualisation scripts in each run, such as drawing milling patterns on an image, and stepped through workflows already automated in fibsemOS, such as overview acquisition, by hand rather than running them. These limitations emerged over full sessions rather than in single actions, and motivated the design of the harness described below. One of the core aims of this design is facilitating continuous improvement over time.

### Harness Design

Our aim was for the agent to step into the operator’s role in a run: to decide when a step calls for its own judgement and when to hand it to the existing automated workflows, which are better suited to repeatable, precise and long-running steps. We designed the harness around three goals:

1. Enable the agent to control the FIB-SEM reliably and safely without supervision.
2. Enable the agent to use and build up the domain knowledge of an experienced operator.
3. Enable the agent to stay effective over extended runs lasting many hours.

The following sections describe what we built for each goal.

#### Goal 1: Safe and Reliable Control

Safe operation is a prerequisite for an agent to do productive work without supervision. We therefore built safety in layers, starting from the instrument’s hardware, then software control, agent permissions and agent behaviour (Fig. 1). At the hardware level, fibsemOS controls the microscope through the manufacturer’s official API, so the instrument’s own interlocks and limits always apply. fibsemOS then adds its own safety checks, which work the same way across different manufacturers instruments. Devices respect their limits, refusing commands and values outside them, and known collision paths are guarded, for example by preventing the light microscope objective from being inserted at specific stage positions. A Safety Halt prevents any connected device from acting until an operator clears it. A control lease ensures that only one party acts at a time, so the agent cannot act while the operator is working in the user interface. Finally, the operator can always override the agent immediately by pressing Stop.

**Figure 1.**
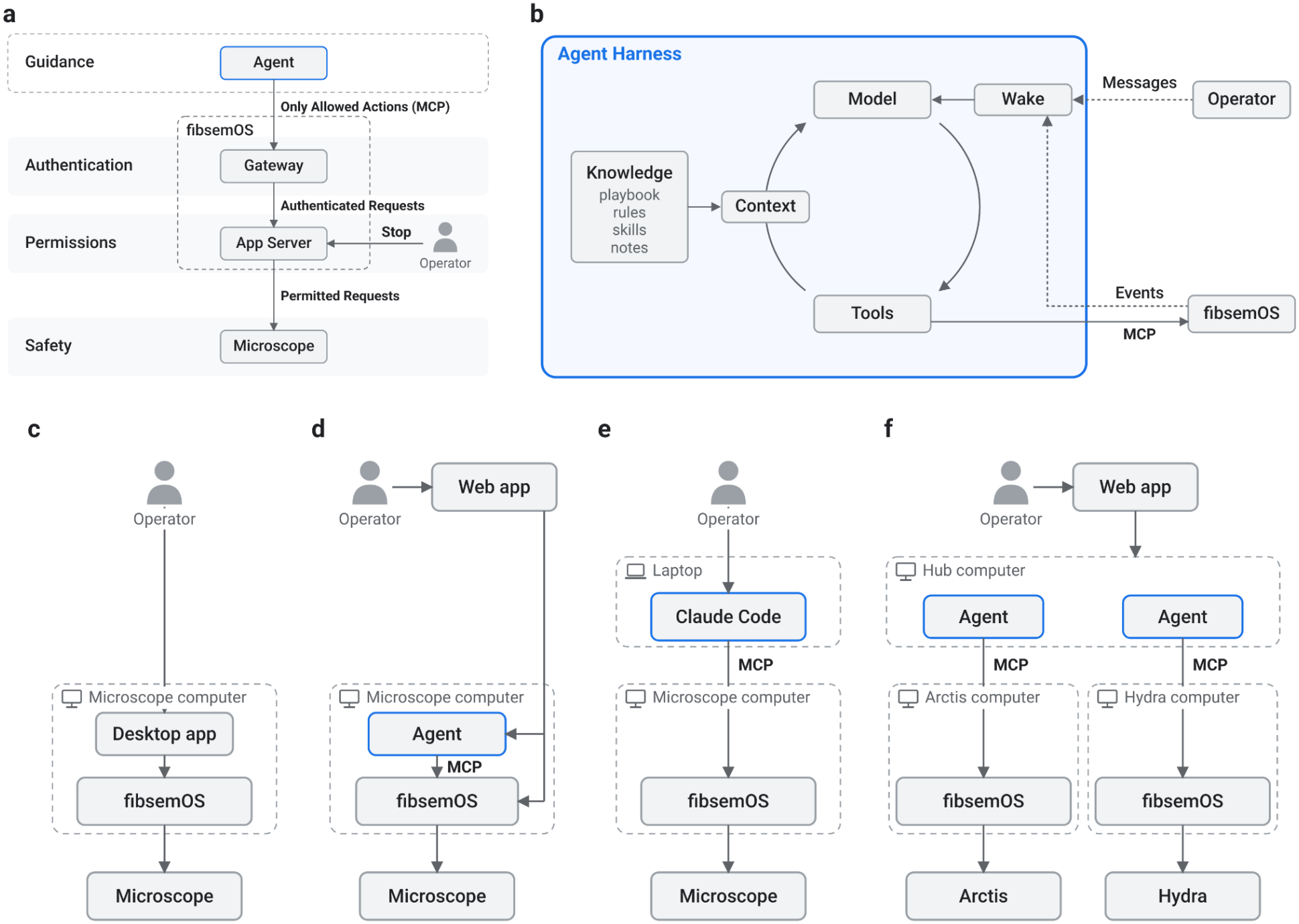
The fibsem agent: harness, safety layers and modes of operation. (a) Safety layers. Guidance: the agent follows its rules and skills. Authentication: only agents paired by the operator can connect via the Gateway. Permissions: each action is checked against the level set by the operator, who can stop the agent at any time. Safety: device checks in fibsemOS and the microscope’s own limits. Every mode of operation uses the same safety and permission checks before sending requests to the microscope, regardless of where or how the agent is running. (b) Agent harness. The model works in a loop: it calls tools that act on the microscope through fibsemOS, and the results return to its context. Knowledge (the playbook, rules, skills and notes) is added to the context as needed. Between steps the agent can sleep; it is woken by events from fibsemOS, such as a finished or failed milling task, and by messages from the operator. (c–f) Modes of operation. Agents (blue) control the microscope through the same fibsemOS server that the operator uses. (c) Without an agent: the operator uses the desktop app on the microscope computer. (d) An agent runs on the microscope computer, and the operator follows and directs it through the web app. (e) An agent on another computer, here Claude Code on a laptop, connects to fibsemOS on the microscope computer. (f) Agents run on a separate, shared hub computer that connects to the computer of each microscope, with one agent per microscope (here an Arctis and a Hydra); the operator works with all of them through the web app.

The fibsemOS MCP server gives the agent different kinds of microscope and experiment tools. The first are primitives: moving the stage, setting beam parameters, acquiring images and running individual milling stages. The second are operator tools, which mirror what an operator does in the user interface: adjusting contrast, zooming into an image or mapping an image point to the stage. After initial testing, where the agent rewrote these as scripts in every run, these are now exposed as reusable fibsemOS tools. The third are complete tasks, such as overview acquisition, rough milling or polishing, which the agent can run on their own or chain into workflows. The fourth are experiment tools, which let the agent create and record an experiment: its protocol, sites and lamellae, and notes. We also encourage the agent to review its existing tools and to write its own where they fall short, to improve the process.

Every agent, remote or local, must be explicitly authorized at the microscope by the operator, and only one agent can control an instrument at a time. The operator must set the agent’s permission level, which determines how it may act: Watch (read only), Assist (each action is a request the operator approves) or Drive (full control), and calls above the agent’s level are refused. In addition, potentially unsafe actions that the agent does not need, such as venting the chamber, are not exposed to it at all. At the agent level, every agent is given a few specific rules, such as stopping and informing the operator after a hardware error, and the operator can interrupt the agent immediately with a message, whatever it is doing. Code execution is an optional permission. When enabled, the agent’s code runs in a sandbox limited to its session folder and experiment files, without network access or credentials, so the MCP tools remain the only route to the microscope. Every action by the agent or the operator is recorded in the experiment’s event log for possible review after the run.

#### Goal 2: Domain Knowledge and Experience

An experienced operator knows how a sample behaves during milling, which sites are worth milling and how to resolve problems on the microscope. The agent can draw on this knowledge from three sources: instructions written in advance by operators, feedback from the operator during a session, and its own notes from experience. Written instructions are organised as skills that the agent reads when a task calls for them, layered from general to specific (see methods).

During a run, the operator can give feedback as messages, notes on the experiment, or annotations on images, for example marking a good site or where to place a lamella. The agent records this feedback and its own observations as notes in the experiment. Anything useful beyond the current run, such as how a particular instrument or sample type behaves, is written to a local knowledge store that it can read in later runs. More structured learning across runs, instruments and experiments is a goal of future work.

#### Goal 3: Extended Runs

Each run starts from a standard experimental objective, stated in natural language. We also provide sample information the agent cannot infer, such as the identity of the grids. After a short intake, the agent writes a plan with the goal, the rules and the steps it will take, grouped into phases that follow the workflow. It records its progress in the plan, which the operator can review or edit at any time. Because the plan and the experiment record hold the state of the run, the context can be reset at the end of a phase without loss of progress.

Judgement decisions, such as placing milling patterns, require the analysis of many high-resolution images. The agent delegates these tasks to a worker subagent, which uses its own context and returns only its result. A verifier subagent checks high-value decisions, such as site selection and when to stop polishing, given the evidence but not the agent’s reasoning.

Much of a run is spent waiting for automated routines such as milling. The agent sleeps and is woken by events. Errors and operator messages wake it immediately, while routine events arrive as a digest when the task finishes. It can also choose events that should wake it and set timers.

### Application: autonomous preparation of cryo-lamellae from natural language instructions

Preparing cryo-lamellae for electron tomography requires a combination of image interpretation, precise instrument control and sustained supervision over many hours.

We tasked the agent (using the harness described above) with carrying out this workflow autonomously, with human involvement limited to loading the sample and providing initial prompt. The agent selected sites and positioned milling patterns, two tasks that previously required an operator in our workflow. It then supervised automated rough milling and used images acquired during polishing to decide when to stop thinning each lamella.

In a representative experiment, the agent surveyed a grid of vitrified retinal pigment epithelial (RPE-1) cells on a Thermo Scientific Arctis cryo-FIB-SEM and set up 11 sites for milling (Fig. 2a). The prompt given for this experiment is in the supplement. At each site, the agent positioned milling patterns relative to the local cellular morphology and monitored the progress of milling. Over 10.1 h, it produced seven intact lamellae with final thicknesses estimated from focused ion beam (FIB) images of 145– 174 nm. Apart from protocol instructions in the first 4 min and a single instruction to limit the run to one grid, the experiment required no operator input.

**Figure 2.**
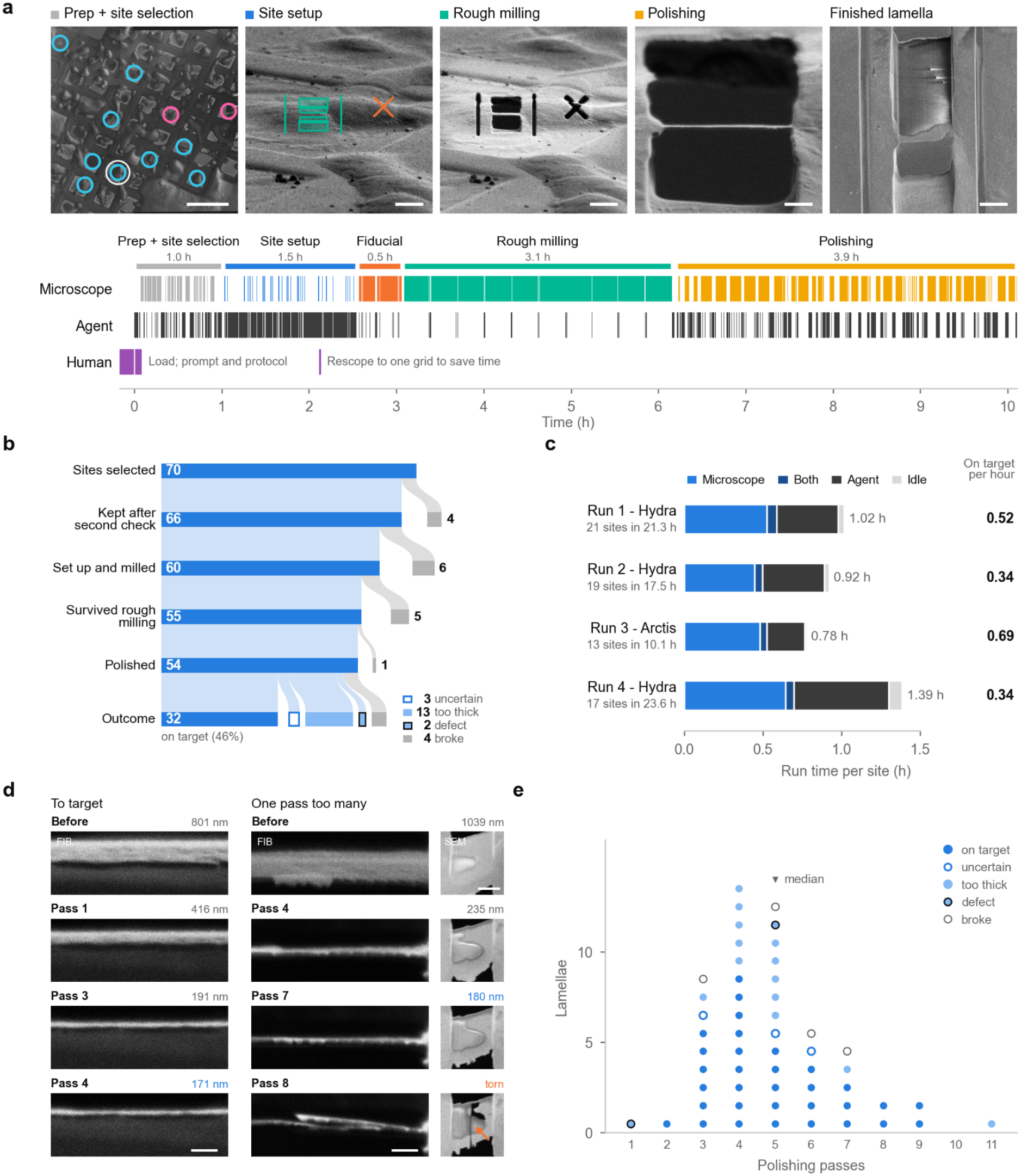
Fully agentic lamella preparation post run analysis.(a) One unattended run on a grid of RPE cells. Top: SEM overview with the 11 sites the agent selected (cyan, first tier; pink, second tier; white ring, example site), followed by FIB views of the example site with the planned cuts (green, trenches and stress-relief cuts; orange, fiducial), after rough milling and after the final polishing pass, and an SEM view of the finished lamella. Bottom: timeline of the run. Upper row, microscope active (imaging, stage moves, milling or coating), coloured by phase; middle row, agent active (model time of the lead agent and its subagents); bottom row, operator (purple): loading the grids into the autoloader before the session began (about 10 min) and the prompt and protocol instructions after it (5 min), and a single remote instruction at 2.1 h that limited the run to one of the two loaded grids to save time. The rows can overlap. The prep + site selection phase (grey) covers protocol setup, grid loading, focusing, overviews, visits to candidate sites, protective coating and a second agent’s check of the site list. (b) Fate of the 70 sites selected in four runs on seven grids. Grey branches, sites lost at each step. The 54 lamellae where polishing was attempted ended: on target (dark blue), intact and with a FIB thickness reading ≤200 nm; uncertain (open blue), intact but with a reading that could not be called; too thick (light blue), intact but stopped at a reading above 200 nm; defect (light blue, dark outline), intact but with coating left above the lamella or a double lamella; broken (grey). (c) Run time per selected site for each run, split into time the microscope was working, the agent was thinking, both, or neither (idle). Left: sites and run time of each run. Right: on-target lamellae per hour of run time. Instrument faults and pauses excluded. (d) FIB views and thickness readings after successive polishing passes, for a lamella polished to target (left; pass 2 not shown) and one deliberately thinned until it tore (right; arrow, tear in the SEM view). (e) Polishing passes per lamella (n = 54); each dot is one lamella (dark blue, on target; open blue, uncertain; light blue, too thick; light blue with a dark outline, defect; open grey, broke) and the triangle marks the median. Scale bars: a, 200 µm, 10 µm, 10 µm, 2 µm and 5 µm (left to right); d, 1 µm (FIB) and 5 µm (SEM).

To assess performance across samples and instruments, we conducted four runs spanning seven grids on two cryo-FIB-SEMs (Fig. 2b). Of 70 sites selected by the agent, 54 progressed to polishing and 50 yielded intact lamellae. All four breakages during polishing occurred when lamellae from one Hydra run were polished again on a second day (aiming for an updated thickness target). We included the final outcomes of this second polishing session in the analysis.

We classified 32 lamellae (46% of selected sites) as on target, defined as intact lamellae with a final agent-estimated thickness within its target of ≤200 nm. For three additional lamellae, the position of one edge was ambiguous in the final FIB image, precluding classification. Of the remaining 15 intact lamellae, 13 exceeded the thickness threshold and two exhibited structural defects. For the Arctis session, the FIB-measured thickness was 140-180 nm, and thickness measured in the tomograms were 180-230 nm (Table S1). TEM overviews are shown in Figure S3. If thinner lamella were required, this calibration could be used to instruct the agent to mill for a different target or stop criteria.

Across the four runs, lamella preparation required 0.8–1.4 h per selected site, corresponding to 0.3–0.7 on-target lamellae per hour after excluding instrument faults and pauses (Fig. 2c). The microscope was active for 50–70% of each run, while model inference occupied approximately 40–60% of run time. These activities overlapped for only about 5% of run time. The time spent awaiting agent decisions varied markedly across stages of the workflow. In the representative run, the microscope awaited agent decisions for 87% of site setup and 39% of polishing, compared with only 3% of rough milling (Fig. 2a).

To identify which decisions occupied the agent during site selection and setup, we analysed the session transcripts from all four runs (Methods and Supplement).

These stages accounted for about 20% of total run time, and we estimated that model inference occupied 63% of this interval. The agents spent 22% of their time selecting sites, 23% acquiring images and establishing beam coincidence during setup and 21% obtaining second opinions on site lists and proposed placements. Agent actions and their timings for site selection are shown in Table 2.

**Table 2.** Sequence and timing of a candidate site visit.

| **Step** | **Agent action** | **Inference before action** | **Tool call** |
|---|---|---|---|
| 1 | Move the stage to the candidate site. | 0–3 s | 4–6 s |
| 2 | Acquire paired SEM and FIB images at a field width of 150–200 µm. | ~2 s | 10–24 s |
| 3 | Identify the cell, inspect the surrounding film and locate grid bars in the FIB image. | 8–24 s | — |
| 4 | If the site remains a candidate, match a landmark across both images, measure the offset, adjust the stage height and acquire a second image pair. | 5–26 s | 15–40 s |
| 5 | Record the site grade, decision to retain or reject the site, reason and site description (grid_set_sites). | 4–18 s | 0 s |

#### Image-guided adaptation of milling and polishing

The degree of supervision the agent exercised varied considerably between stages of milling. The agent largely relied on automated execution of the predefined protocol for rough milling but took a more active role in polishing. Each polishing pass removed a thin layer of material from one or both faces of the lamella. After each pass, the agent acquired a FIB image, which it used to estimate the remaining lamella thickness and decided whether to mill again (Fig. 2d). In one example, the estimated thickness decreased from 801 nm to 416, 210, 191 and finally 171 nm over four passes, at which point the agent stopped, having reached the requested range of 150–175 nm.

Two sources of variation complicated the choice of where and how much to mill, and required deviation from a fixed protocol. First, after rough milling, the center of the remaining slab was displaced from its planned position by a median of 240 nm (n = 46). This is commonly observed as the sample deforms during milling. At 13 of these sites, the 300–400 nm polishing window specified by the starting protocol would have extended beyond the edge of a 1 µm slab centred at the observed position. Second, the amount of material removed for a given pattern separation varied between sites. Across the 54 lamellae that underwent polishing, the agent performed between one and eleven passes per lamella (median, five; Fig. 2e).

Together, these results demonstrate that an agent can assume many of the responsibilities of an experienced microscope operator over the course of an entire experiment. Given an experimental objective and access to existing microscope automation, the agent selected promising sites, planned and supervised milling, and adapted its approach to the behaviour of each lamella. Across two instruments and seven grids, these decisions were made with no human intervention, enabling autonomous preparation of cryo-lamellae over extended experimental runs. The outcome of each experiment, however, reflects the cumulative effect of many such decisions, making it difficult to assess the quality of any one decision in isolation.

### Offline Agent Evaluation

Running the agent on the microscope shows how it performs in production work (Fig. 2), but these runs are expensive in instrument time and sample, and cannot be repeated. We therefore evaluated single decisions offline, as static cases taken from agent runs and graded by a human expert, so the same decision can be repeated across models and setups (Fig. 3). We also developed a microscope simulator, which at this stage we use for development testing of the agent, but will in the future be used to evaluate whole runs (details in Supplement).

**Figure 3.**
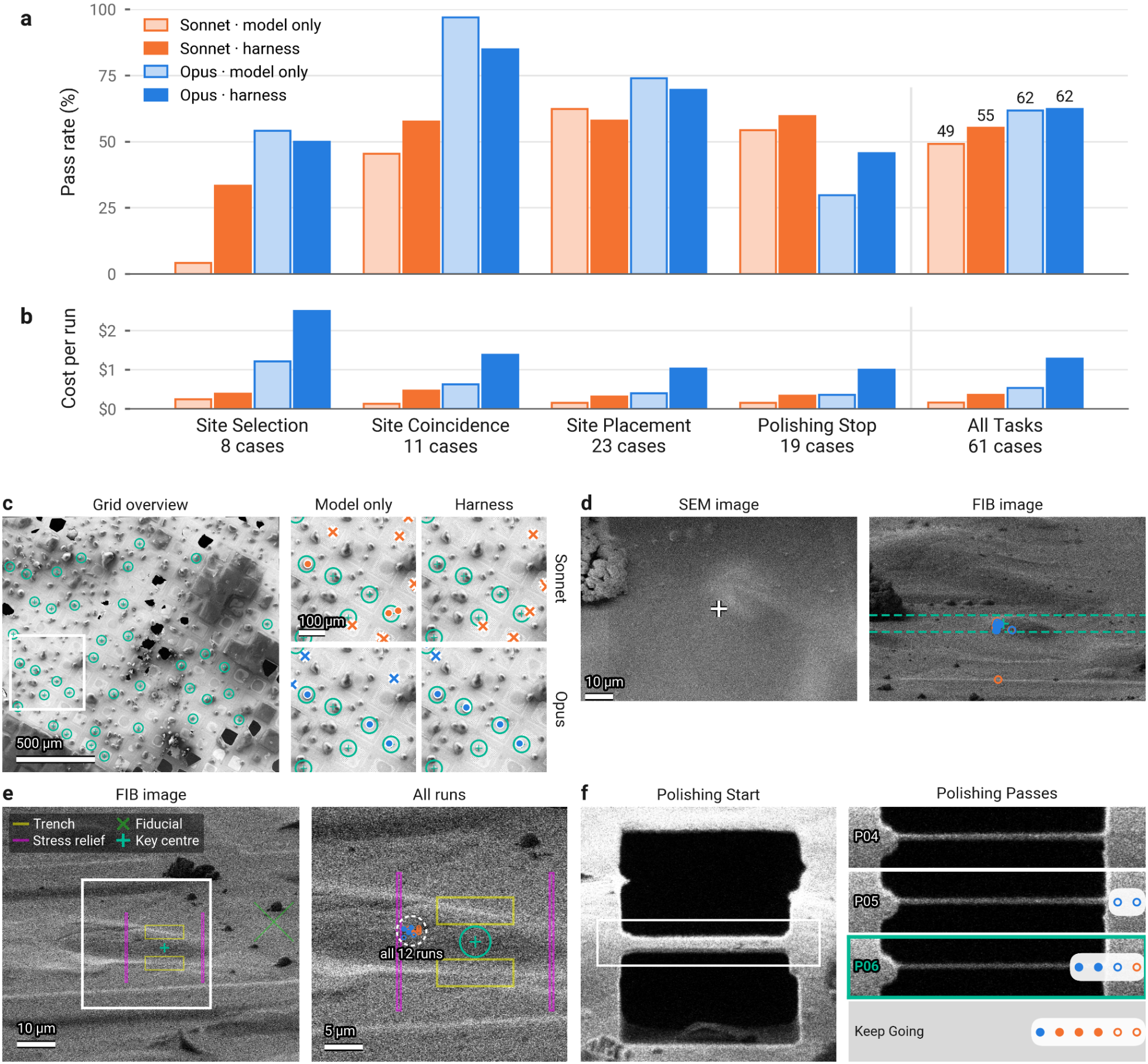
Offline Agent Evaluations. Colour is the model (Sonnet orange, Opus blue). A light bar or hollow marker is *model only*; a solid bar or filled marker is the *harness*. Green marks the operator’s answer. Each case is a single decision taken from an agent run on the microscope and graded by an operator. Every setup ran every case three times (61 cases, 183 runs per setup). (a) Percentage of runs that pass, for each task and setup, in workflow order. All Tasks pools every run, so tasks with more cases carry more weight. Site placement is graded per placement (acceptable or not) rather than by distance to a single position, because several placements can be acceptable. (b) Mean cost per run in USD, where a run is one instance of the task. In short static cases, the harness’s fixed overhead inflates its cost relative to the model only. (c–f) One example case per task, with the answers of all 12 runs (3 per setup). (c) Site selection. Left: grid overview with the operator’s good cells (green rings); the white box is the region shown on the right. Right: that region for each setup (columns: model only, harness; rows: Sonnet, Opus); a dot is a pick on a good cell, a cross is any other pick. (d) Site coincidence. Left: SEM image; the agent is asked where its centre (white +) lies in the FIB image. Right: FIB image with the operator’s answer (green +), its tolerance in y (dashed green lines, ±3 µm) and each run’s answer. (e) Site placement. Left: FIB image with the operator’s lamella milling patterns as drawn by fibsemOS (trenches yellow, stress relief magenta, fiducial bright green) and its centre (green +); the white box is the region on the right. Right: the lamella centres of all 12 runs (dashed circle) against the operator’s placement (green +). (f) Polishing stop. Left: the lamella at the start of polishing (first pass, P01); the white box is the region shown on the right. Right: that region after the last three passes (P04 to P06), with the operator’s stopping pass framed in green. Dots show where each run stopped; *Keep Going* holds runs that did not stop on any pass shown.

The static cases cover four tasks in the order of the workflow: site selection (pick good sites for lamellae on a grid), site coincidence (find the same point in the SEM and FIB images), site placement (place the milling patterns for a lamella) and polishing stop (decide when to stop polishing). We ran each case with two models in two setups: model only (code execution, without the fibsemOS tools, skills or rules) and harness (the same harness used in the agent runs on the microscope).

We ran each case with two models from Anthropic’s Claude family: Opus 5.5, designed for complex reasoning, and Sonnet 5.5, a faster, lower-cost alternative. Across all tasks, Opus 5.5 passed 62% of runs both with and without the harness, and Sonnet 5.5 passed 49% without and 55% with it (Fig. 3). On single decisions, the harness therefore made no detectable difference for Opus and a small one for Sonnet, while more than doubling the cost per run, although the harness’s fixed overhead inflates this ratio on short static cases. This is not surprising, since most of what the harness provides (safe control, domain knowledge and context management over long runs) is not exercised by a single decision. The clearest exception was polishing stop, where the harness raised Opus from 30% to 46%. Without the harness, the prompt only states that the sample is precious, whereas the polishing skill describes the objective and the conditions for stopping. We think the generic statement made Opus more cautious: without the harness it stopped too early in 37 of 57 runs, compared with 27 of 57 with it, while Sonnet stopped early and late about equally often (11 early and 15 late without the harness, 12 and 11 with it). Without the harness, agents also repeatedly wrote the same image-processing scripts (for example cropping and measurement) for each case, the same repeated work we saw in early agent runs and that the harness tools replace.

## Discussion

Here we show that a general-purpose language model agent can prepare cryo-lamellae with no operator supervision. The agent took on tasks we had yet to automate, including site selection and setup, and supervised others, such as polishing, for which our existing automation was incomplete. This combination opens up a particularly promising route to autonomous microscopy. We can build on years of work automating individual procedures and give an agent responsibility for deciding when to use them, how to judge their success and what to do when the specimen behaves unexpectedly.

How closely an agent supervises milling could depend on the biological question. Consider two grids, one with hundreds of suitable cells and another with a single cell caught in a rare state. An experienced operator might leave an automated polishing routine to run on the first grid and polish the second specimen by hand. In our experiments, we guided the agent to adopt an intermediate strategy, inspecting the result of each polishing pass and adjusting the next one. Such decisions draw on both an understanding of the biological question and considerable expertise in microscopy. In this work, we have begun to capture some of that expertise in tools, instructions and annotated records that can be shared and refined across experiments. In this way, microscopists could extend the reach of their experience across many more experiments. We envisage experts developing a repertoire of such strategies that a biologist could choose from according to the aims of the experiment and the value of the specimen.

This flexibility also gives us considerable opportunity to improve throughput. In our runs, the microscope often waited for the agent during site setup and polishing, yet model inference and microscope activity rarely overlapped (Fig. 2a). An agent could use that time to review images from other sites or plan subsequent cuts. It could also seek a second opinion selectively, for example when the proposed cut lies close to a structure of interest. For a grid with many suitable cells, the aim might be to maximise the number of usable lamellae per hour. For the rare cell, an entire session might be well spent recovering a single target.

The agent can also draw on specialised methods as they become available through fibsemOS and its MCP server. For example, the Adaptive Polishing plugin uses features in SEM images to predict imminent lamella collapse (Glen et al., 2026). An agent could weigh that risk against the benefit of further thinning. We have also begun to explore agentic control of the fluorescence microscope for correlative light and electron microscopy on the Arctis. Real-time fluorescence measurements during milling (Perez et al., 2026; Sica et al., 2026; Wang et al., 2025) could allow us to give the agent a more biologically meaningful objective, such as retaining a particular fluorescent punctum in the thinnest lamella that can be prepared around it. Our experience suggests agents can quickly adapt to these new tools.

One exciting lesson of this work is that the same agent that carries out an experiment can help devise a better way to do it. In our early sessions, the agent wrote code to identify cells and grid bars, and came up with a stitching algorithm that is now built into fibsemOS. Further, more open ended experiments have resulted in new routines for SEM alignments, FIB milling, and registration between modalities like SEM and fluorescence. With access to the microscope, agents can check their work and iterate on ideas, running experiments that are time consuming and complicated.

A particularly promising feature of this approach is that advances in general-purpose AI models can translate directly into improvements in microscope operation and experimentation. Better visual reasoning could improve site selection and milling decisions, faster inference could increase throughput, and improved reasoning over long experiments could enable more ambitious experimental designs. The tools, domain knowledge and experimental records developed here can be retained as the underlying models improve, and our offline evaluations provide a means of assessing these improvements before deploying new models on the microscope.

The practical barriers to wider use will also vary between laboratories. Model inference cost approximately $250 for an overnight run in this study. Further, some laboratories cannot send their data to AI providers. More selective use of the agent could reduce costs, while locally hosted models could keep experimental data within the laboratory. Extending the harness to other AI providers is ongoing work. Further, the agent’s behaviour is not deterministic, and it can act in ways we did not anticipate. The safety layers limit what it can do, and the operator can stop it at any time, but we cannot guarantee that it will always act as intended.

Lamella preparation is one step in the cryo-ET process. Automated workflows have already been developed for lamella detection, biological feature segmentation, target selection and tilt series acquisition (Eisenstein et al., 2024). Our longer-term ambition is to go from vitrified cells to 3D reconstruction and averaged structures using natural language instructions with human intervention only required for sample loading and transfers.

## Methods

### Sample Prep

Grids (Quantifoil Au 200 mesh, SiO₂ film, R1/4: 1 µm holes, 4 µm spacing) were glow discharged for 30 s (Pelco easiGlow). Each grid was placed on a 2 µL PBS droplet in a 35-mm, No. 1.5 uncoated glass-bottom dish (MatTek), where surface tension held it in place. Wild-type hTERT RPE-1 cells (ATCC CRL-4000, batch #70076409) were maintained in DMEM GlutaMAX supplemented with 10% (v/v) fetal bovine serum and 1× penicillin–streptomycin (all Life Technologies) at 37 °C and 5% CO₂. Cells were grown to 80–90% of maximum density and detached with 0.25% trypsin-EDTA (Life Technologies) for 10 min at 37 °C. The trypsin was inactivated with complete medium, and the suspension was passed through a cell strainer and counted using trypan blue exclusion. Cells were resuspended at 3 × 10⁵ cells/mL in complete medium, and 3 mL of suspension was added to each dish with minimal disturbance to the grids. Dishes were incubated at 37 °C and 5% CO₂ for ∼4 h. Grids were vitrified in a Leica EM GP2 plunge freezer with the chamber held at 37 °C and 80–90% relative humidity. Excess medium was removed, 3 µL of 5% (v/v) glycerol in PBS was applied, and grids were blotted in the range of 1 - 4 s and plunge-frozen in liquid ethane at −180 °C. Grids were clipped under liquid nitrogen and stored in liquid nitrogen until use.

### FIB milling

Milling was done on Thermo Fisher Hydra Bio and Arctis FIB-SEMs, using Xe plasma. All milling was performed with a 30 kV ion beam at a milling angle of 15° between the ion beam and the grid surface; on the Hydra, grids were mounted in a 35° pre-tilted holder. Lamellae were prepared with the on-grid lamella workflow in fibsemOS (Buckley et al., 2020), run as four supervised tasks: Setup Lamella Position, Mill Fiducial, Rough Milling and Polishing. For each lamella, every task proposed its milling configuration from the protocol and milled only after the agent had confirmed or modified it. Before milling, each grid was coated with a protective organometallic platinum layer using the gas injection system (GIS). A fiducial cross (two 10 × 1 µm lines at 45°, 1 µm deep) was milled at 1 nA, by default 25 µm to the side of each lamella. Rough milling used cleaning cross-sections in two steps. In the first step, two trenches 10 µm wide and 3.5 µm high were milled at 1 nA, leaving a 4.6 µm slab. In the second, trenches 9.5 µm wide and 2 µm high were milled at 300 pA, leaving a 1.6 µm slab. Both steps were milled to a depth of 2–3 µm. Stress-relief cuts, or micro-expansion joints (Wolff et al., 2019), measuring 0.5 × 18 µm were milled 10 µm from the lamella centre, at 1 nA and 1 µm deep on the Hydra and at 300 pA and 2 µm deep on the Arctis. Where a film crack or edge lay close to a site, the agent shortened the cuts to 14 µm. Polishing was performed in successive cleaning cross section passes. After each pass, a FIB image (15–30 µm horizontal field width) was acquired to estimate the remaining thickness (see Quantification and transcript analysis), along with an SEM image to check for damage. Every pass was milled 1 µm deep and was usually 9 µm wide. For each pass, the agent set the beam current, the separation and vertical position of the patterns and the face or faces to be milled. Across the 54 polished lamellae (267 passes), passes were milled at 100 pA while the slab was thick and at 30 pA thereafter. Most passes milled both faces with paired cleaning cross-sections 0.4–0.7 µm high. In 90 passes the agent thinned a single face, using either a rectangle or a trench pair whose opposite pattern was reduced to 0.15 µm or less. Lamellae received 1–11 passes (median 5). Polishing ended once the thickness estimate fell within the target in effect for the run (≤200 nm or 150–175 nm; see Results), or earlier if the agent judged that a further pass risked breaking the lamella.

#### Agent skills

For lamella preparation, a general skill covers working with fibsemOS and the microscope (connecting, imaging, focus, coincidence, stopping on a hardware error); a workflow skill covers the lamella preparation workflow (site selection, protocol, rough milling); and a task skill holds specific task knowledge for polishing (the thickness target, when to stop, how to measure the lamella). Only a few general rules apply at all times; specific reminders sit in the task skills and are read only during that task. The agent was running on the v0.7 development release of fibsemOS. The scripts it created along the way were made with standard image processing libraries. For example, they used a combination of agent finding initial positions, followed by image processing to extract region or boundary for cells, and tuning processing scripts to fit for grid bars/outline.

### Cryo electron tomography

Tilt series were collected on a Titan Krios G4 transmission electron microscope (Thermo Fisher Scientific) operated at 300 kV with XFEG source. The microscope was equipped with a Selectris X energy filter and a Falcon 4i direct electron detector (Thermo Fisher Scientific). Data were acquired with SerialEM (v4.3.0beta) (Mastronarde, 2005).

Individual lamellae montages were acquired at 3600x (3.45 nm/pixel) as 3x3 montages, with a −75 µm defocus and a 20 eV energy filter slit. Tilt series were acquired with a dose-symmetric tilt scheme with a group size of 2 from −51° to +51° stage tilt in 3° increments (without accounting for the lamella pre-tilt). Images were recorded at a nominal magnification of 81,000x, corresponding to a pixel size of 1.56 Å at the specimen level. The energy filter slit was 10 eV and the target defocus was −3 µm. Tilt images were recorded in EER format with an exposure time of 0.76 s. The electron dose was 3.9 e⁻/Å² per tilt image, for a cumulative dose of ∼136 e⁻/Å² per complete tilt series.

### Quantification and transcript analysis

#### Runs and records

We analysed four unattended runs on RPE cells, three on the Hydra and one on the Arctis (seven grids, 70 selected sites). For each run we used the workflow’s own records (the task history and an event log holding every proposal, decision, protocol edit, agent note and thickness reading, with timestamps), the saved FIB and SEM images, and the transcripts of the agent sessions.

#### Outcomes

Each site was given one outcome from the run records and its final images. A lamella was on target if it was polished, intact, and its final FIB thickness reading was 200 nm or less. The reading is a measurement of the width at half maximum of the lamella band in the FIB image.

#### Timing

Run time goes from the start of the agent session to the last instrument activity, leaving out instrument faults. The microscope was counted as busy during workflow tasks, less the time a task waited for an agent decision, plus the agent’s direct microscope commands and 15 min of manual loading per Hydra run. Agent thinking time is the sum of gaps between consecutive transcript events of the lead agent and its subagents, merged where they overlap and leaving out gaps over 15 min; we estimate it is accurate to about 10%.

#### Activity analysis of site selection and setup

We analysed the part of each run from the start of the agent session to the start of the first fiducial milling task, together with any later site setup tasks, with the same exclusions as for timing. From the session transcripts we rebuilt the sequence of actions of each agent (the lead agent and each subagent call). Each action was given its own duration and the thinking time that preceded it, so that thinking time is attributed to the action it produced. Agent time is the sum of the two, over all agents (12.8 agent-hours, of which 9.9 h was thinking); agents rarely worked at the same time, and summed and merged thinking times differ by 1%.

#### Activity labels

The action records (7,294 actions) were written out as text in 15 parts. Instances of a language model (Claude Opus 5.5) each read one or two parts in full and divided every agent’s actions into consecutive stretches with a single purpose, giving each stretch one of 16 activity codes from a written codebook (for example visiting a candidate site, coincidence, placement or record keeping). Reviewer and verifier calls were coded whole. The model assigned codes only: durations were summed per code by script, and the codes were grouped into ten categories. To test repeatability, parts holding 30% of the agent time were labelled a second time by a separate instance. The two labellings agreed on 96% of agent time. Both used the same model, so this measures the stability of the labels, not their accuracy.

#### What the agent considered and decided

The model’s reasoning text was not retained in the transcripts, so it was inferred from the record around each period of thinking. A script classified every thinking gap (6,535) by the kind of action before it (what the agent had just received) and the kind of action after it (what the agent then did). Separately, 13 instances of Claude Opus each read fuller records of one activity in one run (site selection, site setup, or the review and verification of placements), including the agent’s narration, its briefs to subagents and its written verdicts. Each instance reported the usual sequence of steps, the criteria applied and where they came from, every decision with its stated reason, and, for every thinking gap of 20 s or more, what the agent was working out, as one of ten purposes (for example matching a feature between the SEM and FIB images, or working out distances between milling patterns and grid bars). The purposes were joined to the transcript durations by script. Each set of records was read by one instance, and the subject of a thinking gap is an inference from the actions around it.

#### Evaluations

Static cases were made from four agent runs on two different microscopes (Thermo Fisher Scientific Hydra and Arctis) and cover the four tasks. Each case holds the images and information available to the agent at one decision, and answers are graded by what an experienced operator would do. The set contains 61 cases (8 site selection, 11 site coincidence, 23 site placement and 19 polishing stop), and an example case for each task is shown in Fig. 3. We ran each case three times in each setup with two models, Claude Opus 5.5 and Claude Sonnet 5.5. In the model-only setup, the model can write and run code and read the fibsemOS codebase, but has none of the fibsemOS tools, skills or rules. In the harness setup, it has the same harness used in the agent that runs on the microscope, with the AutoLamella playbook and code execution but without the local knowledge store. Each setup is defined in a configuration file, so further ablations, such as removing skills or subagents, can be run in the same way.

## Use of generative AI

In addition to the experimental applications of AI described in this work, the authors used generative AI tools, including Claude (Anthropic) and ChatGPT (OpenAI), to assist with software development, data analysis, and the drafting and revision of the manuscript. The authors critically reviewed and revised AI-generated content and take full responsibility for the accuracy, integrity, and interpretation of the work.

## Acknowledgements

We thank Josh Radlow, Hannah Seims, and Alex Flaherty at Biohub for assistance during sample preparation.

C.L.T., G.G., N.J., M.K., B.C., D.A.A., and D.P. are internally funded. Funding was provided to P.C. and S.K. from the Chan Zuckerberg Initiative, grant number 2025-366327. Research in the lab of S.K. is supported by the Austrian Academy of Sciences and Boehringer Ingelheim.

