## Supplementary figures and notes for "Agentic control of cryo-FIB-SEM for autonomous lamella preparation"

(1) fibsemOS, Melbourne, VIC, Australia.
(2) Ramaciotti Centre for Cryo-Electron Microscopy, Monash University, 15 Innovation Walk, Melbourne, 3800, VIC, Australia.
(3) Biohub, Redwood City, 94065 CA, USA.
(4) Research Institute of Molecular Pathology (IMP), Vienna BioCenter (VBC), Vienna, Austria
(5) Institute of Molecular Biotechnology Austria (IMBA), Vienna BioCenter (VBC), Vienna, Austria.
(6) Department of Biochemistry and Biophysics, University of California, San Francisco, San Francisco, CA, USA.
(7) Quantitative Biosciences Institute (QBI), University of California, San Francisco, San Francisco, CA, USA.

[†] correspondence to davis.perez@biohub.org

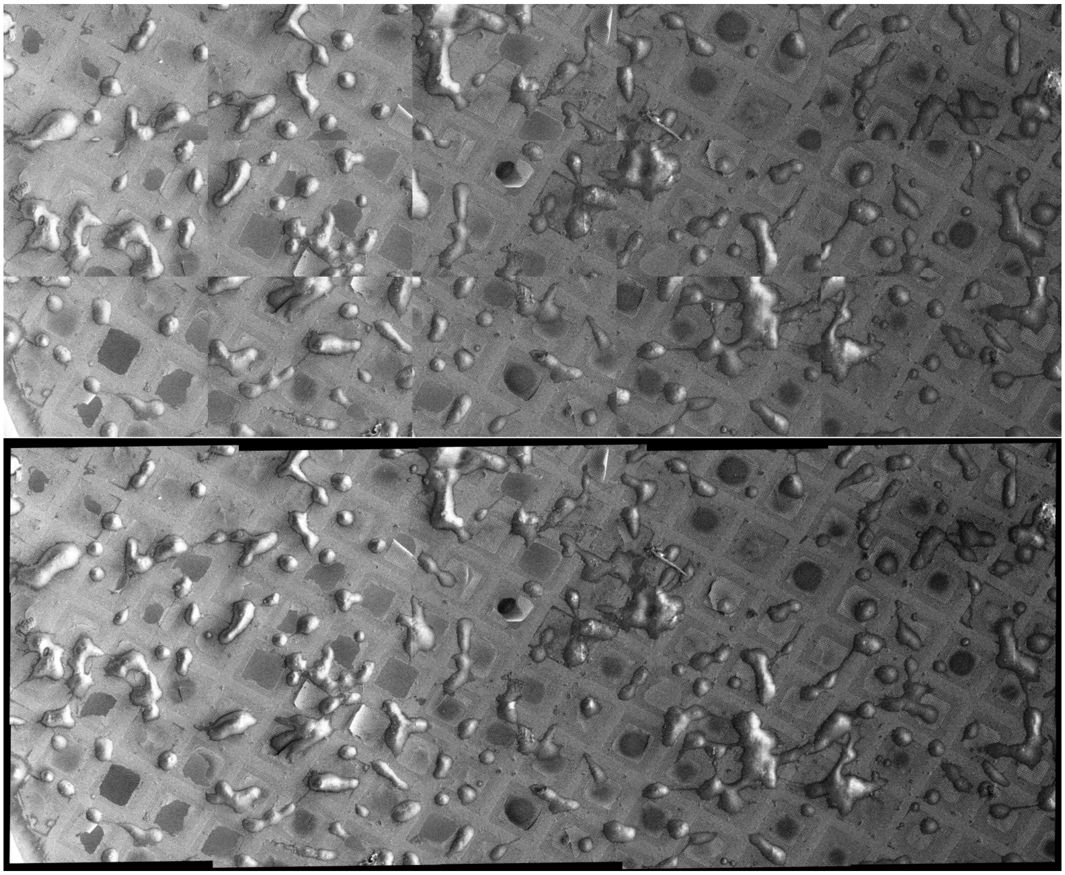

Figure S1. Agent-created improvement to tileset stitching. Unstitched (above) and stitched (below) SEM tileset. The agent created this stitching algorithm unprompted, for its own work. It worked so well we incorporated it into the default overview tools in fibsemOS.

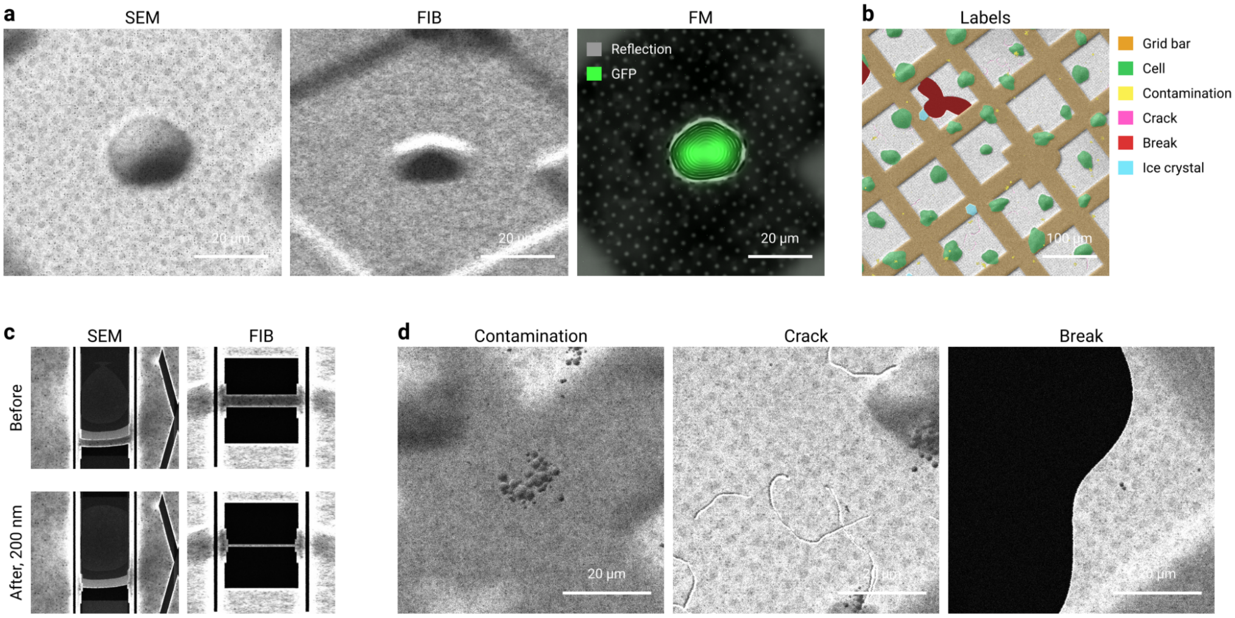

Figure S2. fibsemOS simulator. As part of this work, we developed an improved version of the fibsemOS simulator, in which the sample is a 3D model of objects (grid bars, film, cells and ice) generated from a random seed. Both beams render images of this sample, and milling removes material from it. The simulator replaces the microscope behind the same interface, so the agent uses the same tools as on a real instrument. Because the simulator knows the true state of the sample, cases can be generated and scored automatically. At this stage, the simulator is primarily a development tool: it allows changes to the agent’s behaviour, such as a new skill or harness feature, to be tested cheaply before they are used on an instrument, including with injected faults such as a failed stage move. In future, it will also allow whole agent runs to be evaluated.

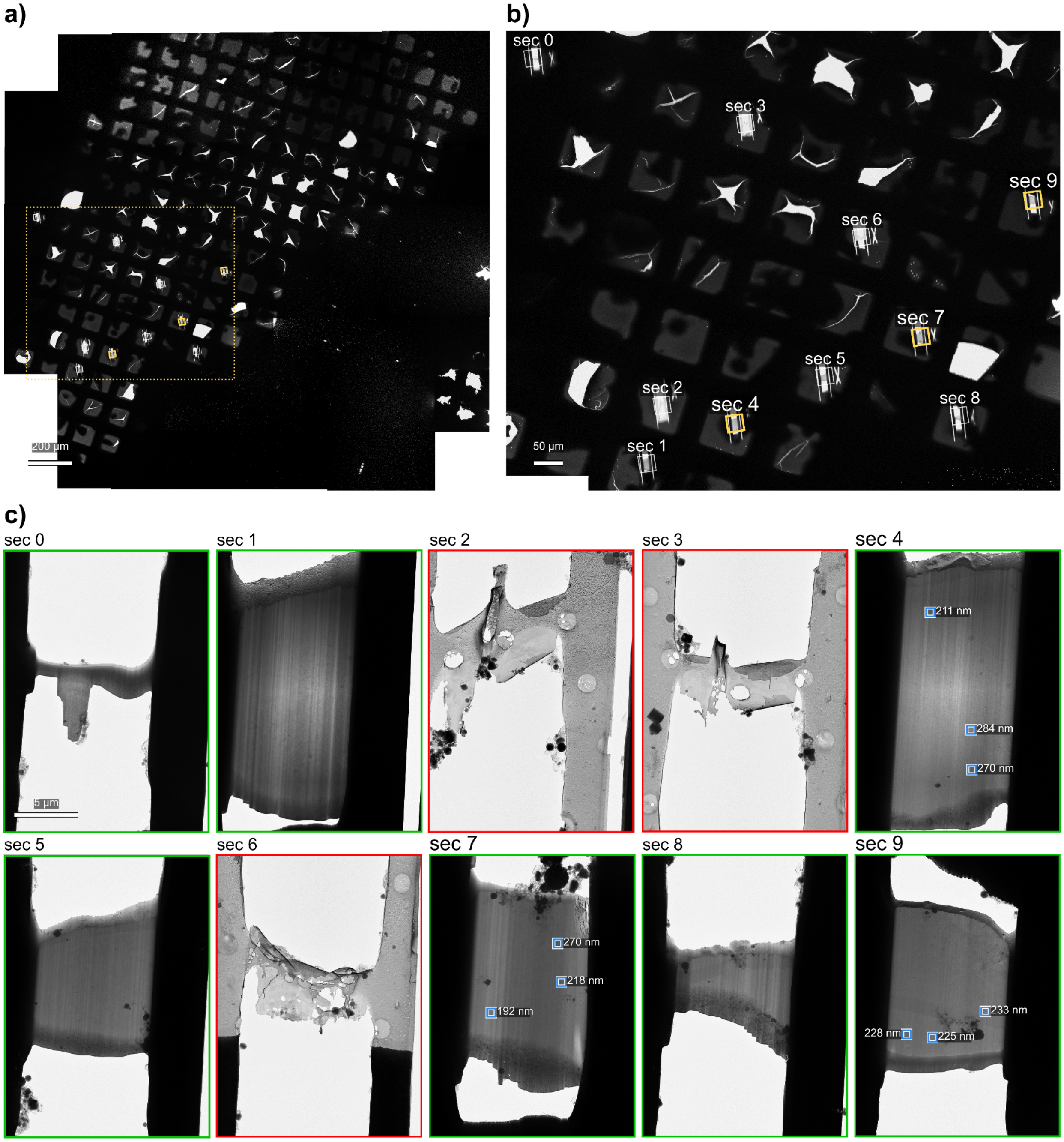



Figure S3. TEM overview of each lamella from the Arctis run. a) Grid overview (LMM, 100×); dotted box = panel b. b) Lamella sites (yellow = lamellae with listed tilt series). c) All lamellae (MMM, 3600×), same scale; boxes = listed tilt series (640 nm record field of view), labelled with thickness. Lamella which the fib-sem agent rated as good are outlined in green, and bad in red.

Table S1. Thickness measured in Arctis FIB vs cryo-ET.

| Lamella | FIB measured thickness (nm) | Thickness measured in 3 tomograms (nm) |
| --- | --- | --- |
| Sec 4 | 171 | 211, 284, 270 |

| | | |
| --- | --- | --- |
| Sec 7 | 174 | 270, 218, 192 |
| Sec 9 | 145 | 228, 225, 233 |

### How agents spent their time during site selection and setup

Across four runs, screening and site selection took 5.3 h and setup of the 66 sites that reached this stage took a further 10.2 h. Together, these stages accounted for 15.5 h, or 21% of total run time after excluding instrument faults and pauses (2.6–5.2 h per run, 17–25%). The largest contribution came from the intervals between successive actions by an agent, which we used to estimate model inference time (Methods). These intervals accounted for 9.8 h (63%) of elapsed time, including 7.4 h of the 10.2 h spent on setup. This estimate includes API latency and overhead from the agent harness.

**We grouped actions by purpose to determine which decisions occupied the agents during these stages.** Summing inference time and the duration of direct tool calls across the lead agent and its subagents gave 12.8 agent-hours. Three activities accounted for nearly two-thirds of this time. Acquiring usable images and establishing beam coincidence during setup took 2.91 h (23%), choosing sites took 2.81 h (22%) and obtaining second opinions on site lists and proposed placements took 2.64 h (21%). Assessing sites after coating and placing the milling patterns took a further 1.76 h (14%). By comparison, polling the workflow for updates took 0.40 h across 818 calls.

*Site selection.* Visits to candidate sites accounted for 2.26 of the 2.81 agent-hours spent choosing sites. At each visit, the agent used paired SEM and FIB images to assess the support film around the cell and the clearance between the cell and nearby grid bars. These images often changed the assessment made from the SEM overview. In the Hydra run 2, for example, the agent downgraded four of eight grid squares initially graded as good to doubtful. During candidate visits, 51% of estimated inference time immediately followed image acquisition and 76% occurred in intervals shorter than 15 s.

A visit typically took 20–30 s when the agent rejected the site after one image pair and 90–100 s when it retained the site after a stage height correction. Inference time is estimated from transcript intervals. A dash indicates that no tool was called.

*Beam coincidence and pattern placement.*

After protective coating, the cell outline and grid bars were often difficult to distinguish. To establish coincidence, the agent repeatedly cropped paired SEM and FIB images to identify common landmarks, measured their displacement and adjusted the stage height where necessary. Establishing coincidence alone accounted for 1.49 h of estimated inference time and 0.66 h of tool calls. For placement, the agent overlaid the proposed milling patterns on the FIB image and checked the clearance of the trenches, stress-relief cuts and fiducial from grid bars, cracks and neighbouring cells.

**The transcripts retained the agents’ actions and narration but little of their reasoning.** We therefore inferred the subject of longer intervals (≥20 s) from the surrounding records (Methods). During beam coincidence, matching landmarks between images accounted for an estimated 55% of the time in these intervals. During placement, assessing distances and adjusting the position of the patterns accounted for 74%. These proportions describe only the longer intervals, which represented 12% of inference time during candidate visits and 68% during placement review.

Table S2. Full and abbreviated procedures for site setup.

| Step | Worker action | Full procedure | Abbreviated procedure |
| --- | --- | --- | --- |
| 1 | Load skills, confirm stage tilt and await the request to set the lamella position. | 15–65 s | 25–35 s |
| 2 | Adjust FIB brightness and contrast after coating and set the ion beam working distance. | Acquire a focus series of 3–12 frames (0.5–5 min). | Use a fixed working distance without a focus series. |
| 3 | Locate the cell beneath the coating in paired SEM and FIB images acquired at a field width of 80–150 µm. | 10–40 s per image pair | 10–40 s per image pair |
| 4 | Establish beam coincidence by matching landmarks, measuring the offset and adjusting the stage height as needed. | 1–3 rounds of measurement, adjustment and reimaging | At most one move, often without a second image pair to confirm alignment |
| 5 | Assess the support film by comparison with the image acquired before coating. | 15–60 s | Combined with step 3 |
| 6 | Overlay the milling patterns and select the point of interest and alignment area. | Several overlays, 10–50 s each | One placement decision, 12–50 s |
| 7 | Consult the reviewer and then the verifier. Revise and recheck the placement as needed. | 2–10 min | Omitted |
| 8 | Record notes and report the decision to the lead agent. | 25–40 s | 12–18 s |

A worker agent performed setup for each site. The first sites in each run generally followed the full procedure. The lead agent or operator subsequently shortened the procedure by combining or omitting steps.

*Review of proposed placements.* In each run, setup workers that consulted the verifier took longer than those that did not. Across runs, median durations ranged from 10.6 to 22.4 min with verification (18 worker calls) and from 1.9 to 5.7 min without it (52 calls). Counts include repeat attempts at the same site. The shorter procedures also omitted steps such as acquiring a FIB focus series or confirming coincidence after a stage move, so the difference in duration cannot be attributed to verification alone.

Of 23 requests to verify a placement, the verifier agreed with 13 proposals, disputed or rejected nine and returned no verdict in one interrupted call. In one Hydra example, the verifier identified a stress-relief cut that overlapped a grid bar. The worker shifted the point of interest by 7 µm, although the revised overlay still showed some overlap. The separate reviewer raised objections in all 25 calls, including seven in which it could not open the images. Disagreement counts therefore include failures to access the evidence and cannot be interpreted as counts of placement errors.

### Prompt from the Arctis run (run on the hub as in Fig 1f)

“On grid Autolamella on RPE cells on the Arctis, the same workflow as the last hydra run. Two grids are in the autoloader in slots 2 and 3. Create a new experiment. I won't be watching, so every decision is yours. Aim for at least 10 lamella per grid; add questionable sites if there aren't enough good ones. Do the GIS Deposition grid task on each grid for 120s after site selection. If a workflow question is waiting, answer it before any other microscope work. Before a long wait, set wake_after. Read the previous RPE experiment run from the notebook, and use the learnings and instructions from that, particularly about spending less time verifying at Setup, and using more pixels for images, around 3072x2048. Use this page as your lab notebook for this experiment: *link*. If you have an issue with connections or microscope hardware that you can't resolve, send a slack message asking for help. In this experiment, you will have access to code and code execution, so use that when you want to. Do not use the iFLM.”

Right after that, the operator noticed they made a mistake in the setup and said:
"Do not load that protocol, make your own"
"Your protocol should be simliar to what was recently done on the Hydra, as you can see in the notebook"

Later:
19:11 a request for an estimate of when the session would finish
*Reply*: Estimate: finished around midday to late afternoon tomorrow, most likely ~16:00-18:00, if Grid-03 yields ~10 sites and nothing hangs.
19:18 "Please adjust the plan to cover just grid 2 then. We will need the microscope for other things tomorrow. We'll leave grid 3 on the autoloader and may start it later."
